# Gametocyte development and *msp1* diversity in symptomatic and asymptomatic *Plasmodium vivax* infections in Ethiopia

**DOI:** 10.64898/2026.12.01.770389

**Authors:** Tassew Tefera Shenkutie, Regan E. Schroeder, Beka Abagero, Cheikh Cambel Dieng, Ikechukwu Nwankwo, Meshesha Tsigie, Geremew Tasew, Getachew Tollera, Lionel Brice Feufack-Donfack, Nimol Khim, Hangjun Ke, Jean Popovici, Abnet Abebe, Eugenia Lo

## Abstract

**Background:** Early gametocyte production enables *Plasmodium vivax* transmission before clinical detection, yet the relationships among clinical presentation, sexual commitment, parasite genetic diversity, and gametocyte production remain poorly understood.

**Methods:** We conducted a cross-sectional study in Arba Minch, Ethiopia, to compare gametocyte burden and expression of gametocyte markers between symptomatic and asymptomatic *P. vivax* infections and assess the assoication with parasite genetic diversity. Expression of sexual commitment regulators, *pvgdv1* and *pvap2-g* and gametocyte markers, *pvs16* and *pvs25* was quantified by RT-qPCR and normalized to *P. vivax aldolase*. Sequencing of the *pvmsp1* amplicon from 107 samples facilitated characterization of multiplicity of infection (MOI) and haplotype diversity.

**Results:** Symptomatic infections had higher gametocyte prevalence and gametocyte density, but the relative *pvs25* expression did not differ between the clinical groups. We found that expression of sexual commitment genes generally showed weak correlations with gametocyte markers, while markers within each functional group were positively associated. We identified 20 *pvmsp1* haplotypes, with MOI ranging from 1-7 and substantial haplotypes overlap between clinical groups. The predominant haplotypes H-1, H-2, and H-5 did not show difference in relative expression of gametocyte markers, suggesting no haplotype-associated differences in gametocyte development and maturation.

**Conclusion:** Our findings demonstrate that asymptomatic *Plasmodium vivax* infections can harbor gametocytes and share similar *pvmsp1* haplotypes with symptomatic infections, highlighting their potential contribution to the human infectious reservoir. Integrating parasite genotyping with gametocyte developmental profiling may provide further insights into the relationships between parasite genetic diversity, sexual development, and transmission potential.

## Background

Despite tremendous efforts in prevention and control, malaria remains a major global health threat. In 2024, an estimated 282 million malaria cases and 610,000 deaths occurred globally, representing an increase of approximately 9 million cases compared to 2023, of which 2.9 million occurred in Ethiopia (1). Ethiopia is one of the East African countries where *P. falciparum* and *P. vivax* are co-endemic. *P. vivax* remains a major public health issue in the country, where it accounts for approximately one-third of reported malaria cases (2).

Several biological features make *P. vivax* especially difficult to be controlled and eliminated (3). Unlike *P. falciparum*, *P. vivax* can form dormant liver-stage hypnozoites that can reactivate weeks to years after the initial infection, causing relapsing blood-stage infections and sustaining parasite reservoirs (4). *P. vivax* also differs from *P. falciparum* in transmission biology. *P. vivax* gametocytes appear early in the peripheral blood, are produced continously, and mature rapidly. They are highly infectious to *Anopheles* mosquitoes (3, 5, 6). In contrast, *P. falciparum* gametocytes undergo prolonged maturation and sequestration before mature transmissible forms circulate in peripheral blood (7). This difference allows *P. vivax* transmission to occur early, often before infection is detected or treated, making gametocyte biology central to understanding *P. vivax* transmission in endemic communities (8, 9).

Gametocytogenesis begins during the erythrocytic stage, where a subset of asexual parasites commit to sexual differentiation epigenetically and develop into male and female gametocytes (7, 10, 11). The sexual commitment process is regulated by the transcription factor AP2-G (10, 12–17), whose activation requires gametocyte development 1 (GDV1) protein, which removes Heterochromatin Protein 1 (HP1) from the genetic locus of *ap2-g* and reverses transcriptional silencing (15). The proportion of asexual parasites commit to sexual development during each erythrocytic cycle, commonly referred to as gametocyte conversion rate, is shaped by parasite-intrinsic factors and environmental cues (12, 18, 19). Although this regulatory pathway has been studied extensively in *P. falciparum*, it remains poorly understood in natural *P. vivax* infections.

Asymptomatic *P. vivax* infections are increasingly recognized as an important barrier to malaria elimination (20). In endemic regions, acquired immunity can suppress parasite densities below the threshold of causing clinical symptoms, allowing infected individuals to carry the parasites without seeking treatment (21, 22). These infections are often submicroscopic, yet they may still contain transmissible gametocytes capable of infecting mosquitoes (3, 23, 24). Previous studies have reported conflicting evidence regarding the contribution of asymptomatic *P. vivax* infections to malaria transmission. Some studies suggested that asymptomatic infections contribute less to transmission due to lower parasite and gametocyte densities than symptomatic infections (24, 25), while others demonstrated that asymptomatic *P. vivax* infections are highly capable of infecting *Anopheles* mosquitoes (26). In addition, while some asymptomatic individuals remain not infectious, they may become infectious when parasite levels exceed the threshold required for mosquito infection because the parasite and gametocyte densities can fluctuate over time. (23, 24). This adds another layer of complexity regarding the contribution of asymptomatic individuals to *P. vivax* transmission.

Beyond parasite density, parasite genetic diversity may also influence transmission potential (27). Complexity of infection and parasite haplotype composition can shape parasite survival, sexual commitment, and gametocyte production (28). Chronic asymptomatic *P. falciparum* infections showed higher complexity of infection than symptomatic infections (29), and parasite genetic factors such as transcriptional regulatory elements can alter gametocytogenesis (30). In *P. vivax*, deep sequencing of the highly polymorphic merozoite surface protein 1 *(pvmsp1)* gene has been widely used to characterize multiplicity of infection, track relapse, and assess parasite population structure (31–34). However, few studies have examined whether *P. vivax* haplotype diversity influences sexual commitment and gametocyte development and maturation in symptomatic and asymptomatic infections (18). This represents a key gap in our understanding of *P. vivax* transmission biology. While asymptomatic infections are widely recognized as hidden reservoirs, the parasite developmental and genetic features that determine their transmission potential remain incompletely defined. Therefore, in this study, we compared gametocyte carriage and density between symptomatic and asymptomatic *P. vivax* infections and assessed whether *P. vivax* clonal variation is associated with sexual commitment and gametocyte maturation. Our findings provide insight into how parasite developmental regulation and genetic diversity may shape the infectious reservoirs in Ethiopia. Understanding these relationships is essential for identifying parasite lineages that contribute disproportionately to transmission and for designing targeted interventions to support *P. vivax* malaria elimination.

## Methods

### Study design, population, and clinical presentations

A cross-sectional study was conducted in Arba Minch town, a malaria endemic areas in southern Ethiopia (35). A symptomatic malaria infection is defined as an individual who has fever (tympanic temperature >37.5 °C) and/or other malaria-like symptoms (diarrhea, headache, muscle aches, abdominal pain, chills) and is confirmed with asexual stages of malaria parasite by microscopy and/or PCR, with no other obvious cause of fever. Patients seeking care at health facilities and exhibiting malaria symptoms were invited to participate and tested for malaria.We enrolled 115 symptomatic infections, of which 101 were *P. vivax* mono and 14 *P. falciparum*/*P. vivax* (mixed) infections.

An asymptomatic malaria infection is defined as an individual who does not experience fever and/or other malaria-like symptoms but is confirmed with asexual malaria parasite stages by microscopy and/or PCR on the day of sample collection. Community-based surveillance was conducted across eight villages in Arba Minch district, where participants were randomly selected from community households and assessed for eligibility. A total of 131 asymptomatic *Plasmodium*-infected individuals, including 122 with *P. vivax* mono-infections and 9 with *P. falciparum/P. vivax* mixed infections, were identified among 2,065 community blood samples collected and screened for *Plasmodium* infection using cytochrome *b*-targeted PCR testing. Overall, only 101 symptomatic and 122 asymptomatic PCR confirmed *P. vivax* mono-infections were considered for our analysis (see demographic details in Supplementary Table 1). Sociodemographic and clinical information of the participants were obtained by structured questionnaires. Venous blood was collected and preserved as dried blood spots (DBS) on Whatmann filter paper using approximately 50 μL of blood. An additional 200 μL of blood was mixed with 800 μL of TRIzol solution in a 1.5 mL cryotube and stored at -80°C until use.

### Molecular confirmation of *P. vivax* infections

DNA was extracted from DBS by saponin/chelex method and genomic DNA was eluted with a total volume of 150 μL TE buffer (36). DNA was stored at -20°C until used for PCR. Molecular detection of *Plasmodium* species was assessed for each sample by amplification of species-specific gene fragments. The small ribosomal subunit ribonucleic acid (18S rRNA) DNA sequence was amplified for all samples, and community samples further amplified using highly sensitive *cytochrome b gene* primers to detect low parasitemia infections which might be missed by 18S rRNA method. PCR conditions were followed according to the published protocols (37–39). The primers for 18S rRNA and *cytochrome b gene* are listed in Supplementary Table 2. Each assay included positive and negative controls with high and low concentrations; 3D7 for *P. falciparum* and 18S rRNA plasmid for *P. vivax* for 18S rRNA targeted qPCR, whereas for *cytochrome b* targeted PCR four positive and two negative in house prepared controls were included (39).

### RNA extraction, cDNA synthesis, and gametocyte-marker quantification

RNA was extracted from TRIzol-preserved blood samples using the phenol-chloroform method, the concentration measured using Qubit assay and preserved at -80 °C (Supplementary file 1). We treated the RNA with dsDNase before reverse transcription. First-strand cDNA was synthesized using Maxima cDNA H Minus Synthesis master mix (5X) (M1682, Thermofisher Scientific, USA) under the following conditions: 25°C for 10 minutes, 50°C for 15 minutes, and 85°C for 5 minutes. No-reverse-transcription (no-RT) and no-template controls (NTCs) were included on each plate to assess genomic DNA contamination and reagent contamination, respectively. The resulting cDNA was stored at -20°C and used for downstream PCR and RT-qPCR amplifications. The early and mature *P. vivax* gametocyte markers, *pvs16* and *pvs*25, alongside sexual commitment markers *pvap2-g* and *pvgdv1* expression were assessed by RT-qPCR using published protocol (40) and newly designed primers (Supplementary table 2). Transcript abundance was estimated using plasmid DNA of known concentrations, serially diluted 10-fold and amplified in five serial dilutions of three replicates on each plate. A standard curve was calculated with a 10-fold dilution of the plasmid DNA concentration. Each 20 µL reaction contained 2 µL of sample cDNA product, 10µL of 2x PowerUp^TM^ SYBR Green master mix (A25742, Thermo Fisher Scientific, USA) and 0.5 µL (10 µM) of each primer. Amplification was performed with an initial denaturation step at 95 °C for 2 min followed by 45 cycles of 30 s at 95°C, 30 s at 56°C and 1 minute at 68°C, with fluorescence acquisition at the end of each extension step, and with a final melting program of 15 s at 95°C, 15 s at 60°C, and a stepwise temperature increase of 0.03°C/s until reaching 95°C. The number of cDNA copies in each sample was calculated using the known concentration of plasmid DNA as follows: cDNA copy number (cDCN) = [(6.02 × 10^23^ copies/mol) × DNA quantity(ng)]/[DNA length (bp) × 10^9^ × 660 (g/mol/bp)] (41, 42). For RNA extraction, 200 µL of whole blood was added to TRIzol, and the extracted RNA was eluted in 30 µL of DEPC-treated water. Subsequently, 2 µL of the extracted RNA was used for cDNA synthesis in a total reaction volume of 20 µL. These volumes were considered when calculating the gametocyte density per microliter of blood. The gametocyte estimation was calculated from the RNA transcript copy number using the model that was previously published (43). Due to parasitemia variations between symptomatic and asymptomatic infections, relative quantification of gene expression is more appropriate compared to absolute quantification. Relative expression of *pvgdv1*, *pvap2-g*, *pvs16*, and *pvs25* were calculated using the 2^-ΔΔCT^ method relative to the reference gene, *P. vivax* aldolase based on the difference in cycle threshold (CT) value between the target and references (ΔΔCT) (44). The amplification of the reference gene was evaluated under the same PCR conditions with the target genes to ensure that its efficiency was within the acceptable range and comparable to that of the target genes.

### *Pvmsp1* amplicon sequencing and data analysis

A 260-bp *pvmsp1* amplicon was amplified using previously published primers with added 5’ adapter sequences for barcoding (31). Illumina-compatible Nextera indices were added to purified PCR products following established protocols (45). Indexed libraries were pooled at equal amounts of DNA per sample and sequenced using Illumina MiSeq 2x150 platform. Sequencing reads were analyzed using HaplotypR implemented through a Docker Image (46). Raw reads were processed to remove low-quality reads, chimeras, and sequencing artifacts and trimmed to ensure a consistent length at 260 base pairs. Demultiplexed identified reads were filtered, and a minimum threshold of 1,000 reads per haplotype per sample was applied to retain high-confidence variants and reduce noise from low-frequency errors. Haplotype inference was performed by grouping sequences that were identical, and each unique sequence was assigned to a haplotype identifier. Given that *pvmsp1* is length polymorphic, haplotypes were evaluated on single nucleotide polymorphisms (SNPs) and indels (47). Thresholds for haplotype calling were determined empirically to distinguish true variants from background noise (34). Multiplicity of Infection (MOI) was defined as the number of genetically distinct *pvmsp1* haplotypes detected per sample after filtering. MOI was calculated as the count of unique haplotypes per sample (34). Haplotype prevalence was calculated as the number of samples in which each haplotype was detected. For network analysis, haplotype sequences were aligned using MUSCLE alignment in AliView (48), exported in phylip format, and imported into PopART alongside a traits table enumerating the number of symptomatic and asymptomatic samples represented by each haplotype (49, 50). A minimum spanning network was generated using an epsilon value of 0. Because the PopART software masks columns containing gaps in the alignment, some nodes include multiple haplotypes that are highly similar but not identical due to these gaps.

### Statistical analysis

Continuous variables, including transcript levels and gametocyte density estimates, were compared between categorical variables including gametocyte detection status, clinical presentation, and different haplotypes using the non-parametric Mann-Whitney U test and Kruskal-Wallis tests. All correlations between gametocyte and sexual commitment markers were assessed by spearman correlation. Relative quantification values used for correlation and regression analyses were log-transformed before plotting and statistical testing, whereas values used for haplotype-based comparisons were analyzed without log transformation. A p-value < 0.05 was considered as statistically significant. All analyses were performed using GraphPad Prism v10.4.1 and JupyterLab v4.2.5-1.

## Results

### Differences of *P. vivax* gametocyte prevalence, density and maturation between symptomatic and asymptomatic infections

Among the 246 participants enrolled in this study, molecular detection of *pvs25* gene expression revealed that gametocyte prevalence was markedly higher in symptomatic than asymptomatic infections (100% vs 60.5%; Figure 1A). Gametocyte density estimated from *pvs25* transcript copy number was also significantly higher in symptomatic infections (*p*<0.001; Supplementary Figure 1). To assess whether this greater burden was accompanied by differences in per-parasite investment in gametocytogenesis, we normalized expression of the early and mature gametocyte markers, *pvs16* and *pvs25*, to the reference gene, *P. vivax* aldolase to account for total parasite biomass variation. Relative *pvs16* expression was significantly higher in symptomatic infections (*p*<0.001; Figure 1B), whereas relative *pvs25* expression did not differ between the infection groups (*p*=0.42; Figure 1C). Although symptomatic infections carried greater gametocyte burden and higher relative expression of the early gametocyte marker, the relative abudance of matured gametocytes per parasite was similar between the groups.

**Figure 1.**
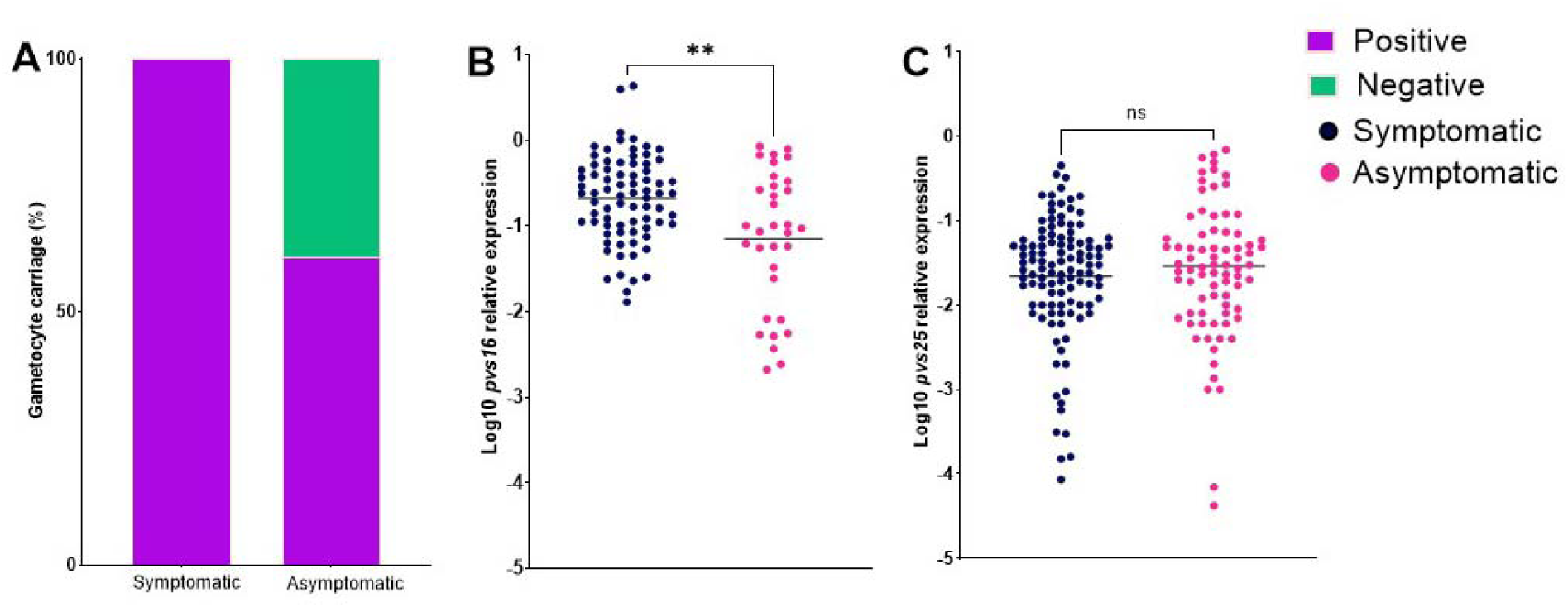
*P. vivax* gametocyte carriage and *pvs16* and *pvs25* markers transcripts. **A)** All symptomatic infections harbor gametocyte stages of *P. vivax* parasite while 60% of asymptomatic infections have the gametocytes. **B)** The relative expression of *pvs16*, normalized to reference gene *P. vivax* aldolase, is higher in symptomatic (blue) compared to asymptomatic infections (pink) (*p*<0.001). **C)** The relative expression of *pvs25*, normalized to reference gene *P. vivax* aldolase, has no differences between symptomatic and asymptomatic infections (*p*=0.42).

Relative *pvs25* expression was not significantly different between *P. vivax* mono-infections and mixed *P. vivax/P. falciparum* infections in either symptomatic (*p*=0.058; Supplementary Figure 2A) or asymptomatic (*p*=0.18; Supplementary Figure 2B) infections.

### Correlations of sexual commitment markers *gdv1* and *ap2-g* with early and late gemtocyte markers *pvs16* and *pvs25*

To complement the assessment of gametocyte abundance, we examined the expression of sexual commitment markers *pvgdv1* and *pvap2-g* among syptomatic and asymptomatic infections. The relative expression of both *pvgdv1* and *pvap2-g* did not showsignificant difference between the groups (*p*=0.5; Figure 2A) and (*p*=0.09; Figure 2B), respectively.

**Figure 2.**
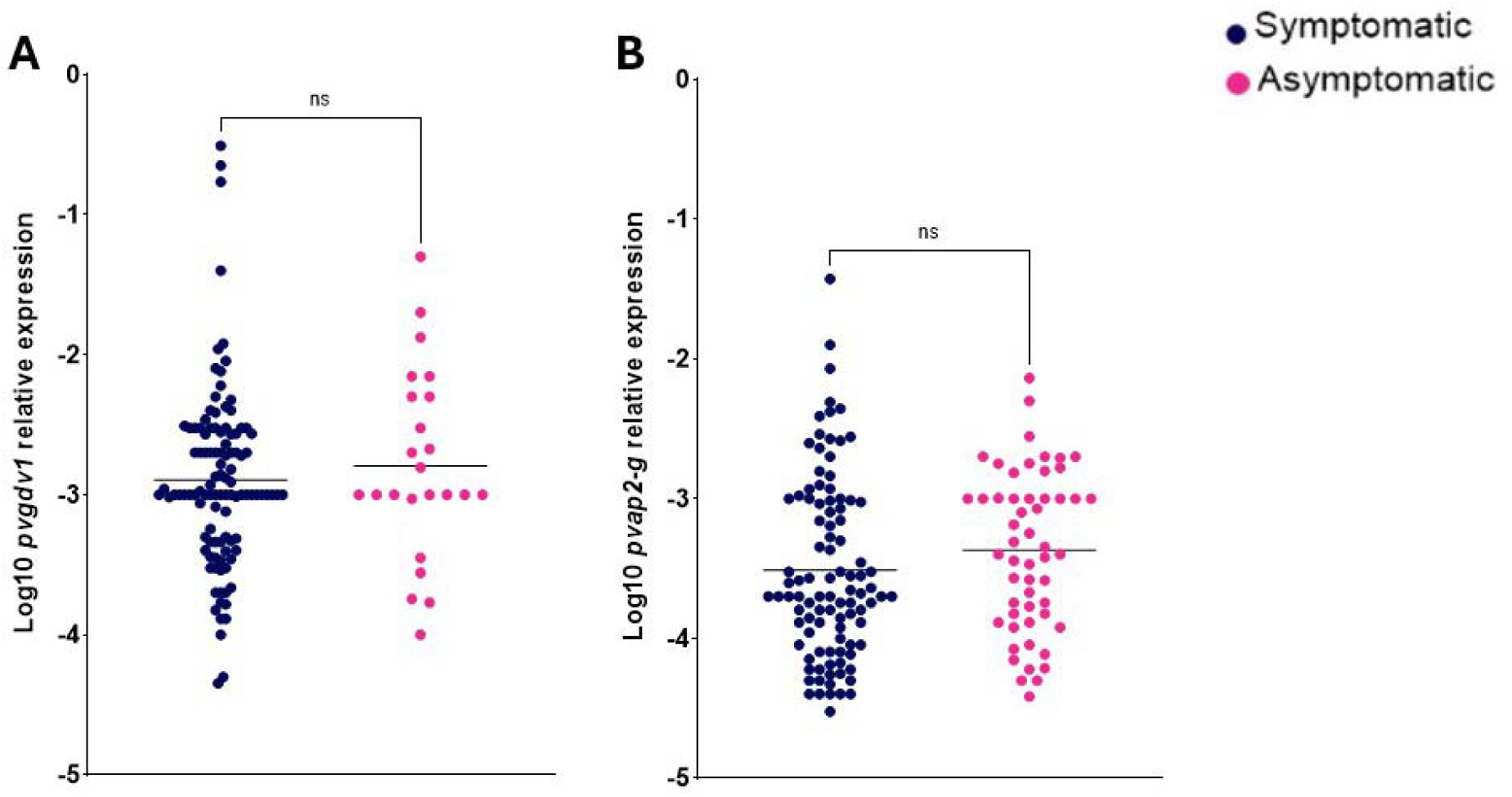
The relative expression of sexual commitment genes among symptomatic and asymptomatic infections. The expression patterns of *pvgdv1* (**A**; *p*=0.5) and *pvap2-g* (**B**; *p*=0.09) are comparable between symptomatic and asymptomatic infections.

We next assessed whether expression of these commitment markers covaried with expression of the gametocyte markers. The sexual commitment markers expression, *pvgdv*1 and *pvap2-g* showed weak positive correlations in symptomatic (ρ=0.34, *p*<0.001) and moderate positive correlations in asymptomatic infections (ρ=0.73, *p*<0.001; Figure 3A) with each other. Similarly, the gametocyte markers, *Pvs16* versus *Pvs25* demonstrated moderate and weak positive correlations in symptomatic (ρ=0.53, *p*<0.001) and asymptomatic infections (ρ=0.49, *p*<0.05; Figure 3B), respectively. The sexual commitment marker *pvap2-g* showed a weak negative correlation with *pvs16* in symptomatic infections (ρ=-0.32, *p<*0.05) and moderate in asymptomatic infections (ρ=-0.51, *p*<0.05, Figure 3C), while *pvgdv1* versus *pvs16* showed moderate negative correlation in symptomatic (ρ=-0.52, *p*<0.001) and no correlation in asymptomatic infections (ρ=-0.45, *p*=0.14, Figure 3D). But, neither of the commitment markers expression had significant correlations with *pvs25* in both symptomatic and asymptomatic infections (Figure 3E and 3F).

**Figure 3.**
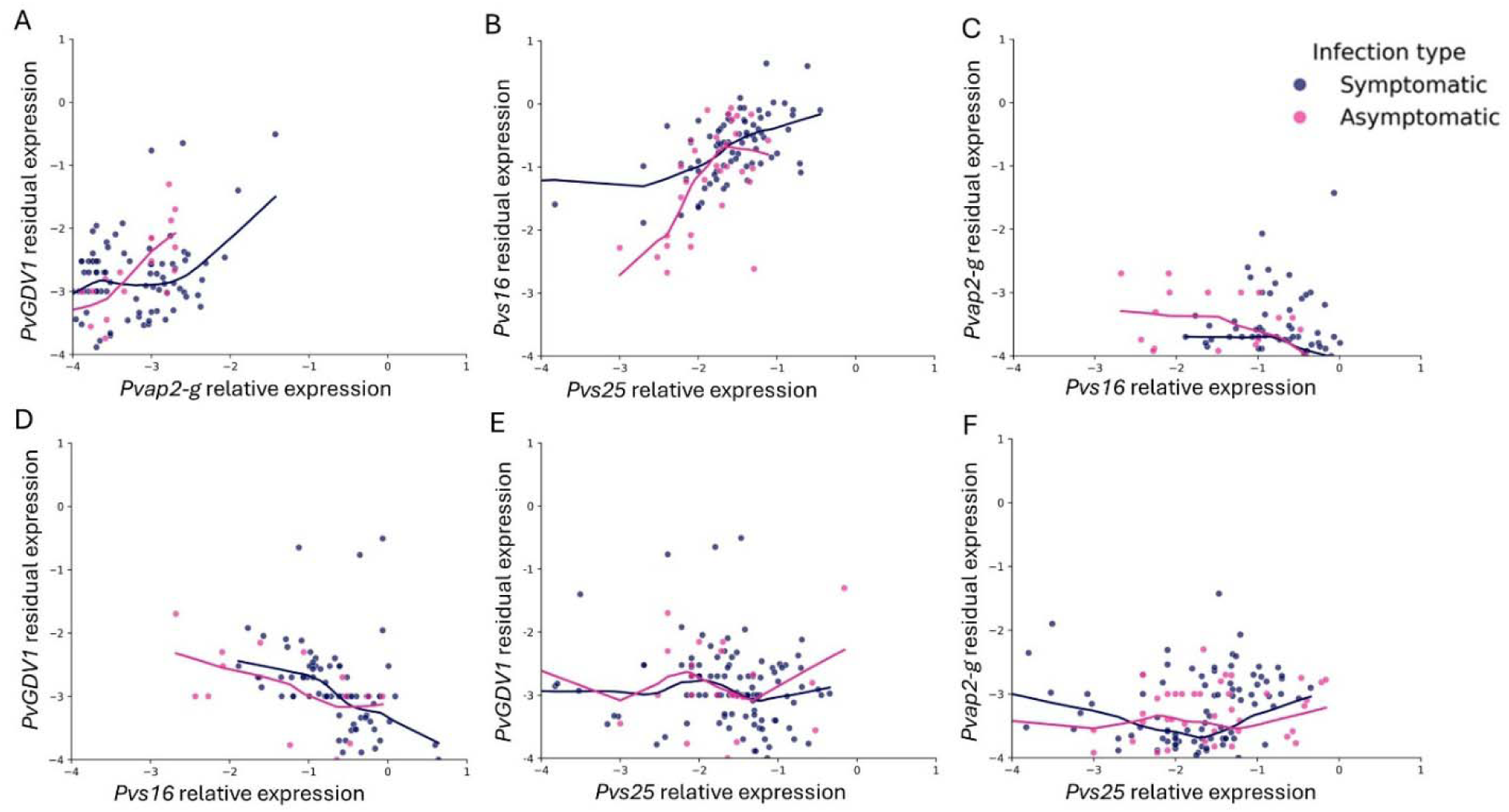
Scatter plots with locally weighted plot smoothing (LOWESS) highlighting the trendline of the data. Statistics have been performed using a Spearman correlation correlating each of the two sexual markers for symptomatic (purple) and asymptomatic (pink) on each plot. Benjamini-Hochberg testing has been used to account for false discovery rate (FDR), and all p-values reported are FDR corrected values. The values in the x- and y-axes represents normalized log10-transformed relative expressions for *P. vivax* gametocyte and commitment genes. **A)** *pvgdv1* versus *pvap2-g* (ρ=0.34, p<0.001 in symptomatic and ρ=0.73, p<0.001 in asymptomatic). **B)** *pvs16* versus *pvs25* (ρ=0.53, p<0.001 in symptomatic and ρ=0.49, p<0.05 in asymptomatic). **C)** *pvap2-g* versus *pvs16* (ρ=-0.32, p<0.05 in symptomatic and ρ=-0.51, p<0.05 in asymptomatic). **D)** *pvgdv1* versus *pvs16* (ρ=-0.52, p<0.001 in symptomatic and ρ=-0.45, p=0.14 in asymptomatic). **E)** *pvgdv1* versus *pvs25* (ρ=-0.2, p=0.06 in symptomatic and ρ=-0.13, p=0.67 in asymptomatic). **F**) *pvap2-g* versus *pvs25* (ρ=0.013, p=0.91 in symptomatic and ρ=-0.016, p=0.91 in asymptomatic).

### Parasite diversity and haplotype relationships showed substantial overlap between clinical groups

To determine whether within-host MOI and parasite genetic diversity influence sexual commitment and gametocyte abundance, we sequenced the highly polymorphic *pvmsp1* amplicon for a subset of 57 symptomatic and 40 asymptomatic samples. The result revealed that, majority of infections were monoclonals, with comparative proportions in the symptomatic 43/57 (75.4%) and asymptomatic groups 26/40 (65%) (F-test=0.6, *p*=0.36). MOI ranged from 1-6 in symptomatic and from 1-7 in asymptomatic infections (Figure 4A). There was no significant difference in clonal variations between infection groups. Across all the sequenced infections, we identified 20 haplotypes, H-1, H-2, H-5, and H-9 accounted for 26.9%, 17.2%, 10.3%, and 8.9% of the haplotypes in the sequenced samples, respectively (Supplementary Table 3 & 4).Several less frequent haplotypes were observed in only one infection group, including H-3, H-6, H-7, H-20, H-23, and H-24 that were found exclusively in symptomatic infections, whereas H-4 and H-17 were only found in asymptomatic infections (Figure 4B). Among monoclonal infections, H-1 and H-5 were most frequent in the symptomatic group, while H-1 and H-2 in the asymptomatic group (Figure 4C).

**Figure 4.**
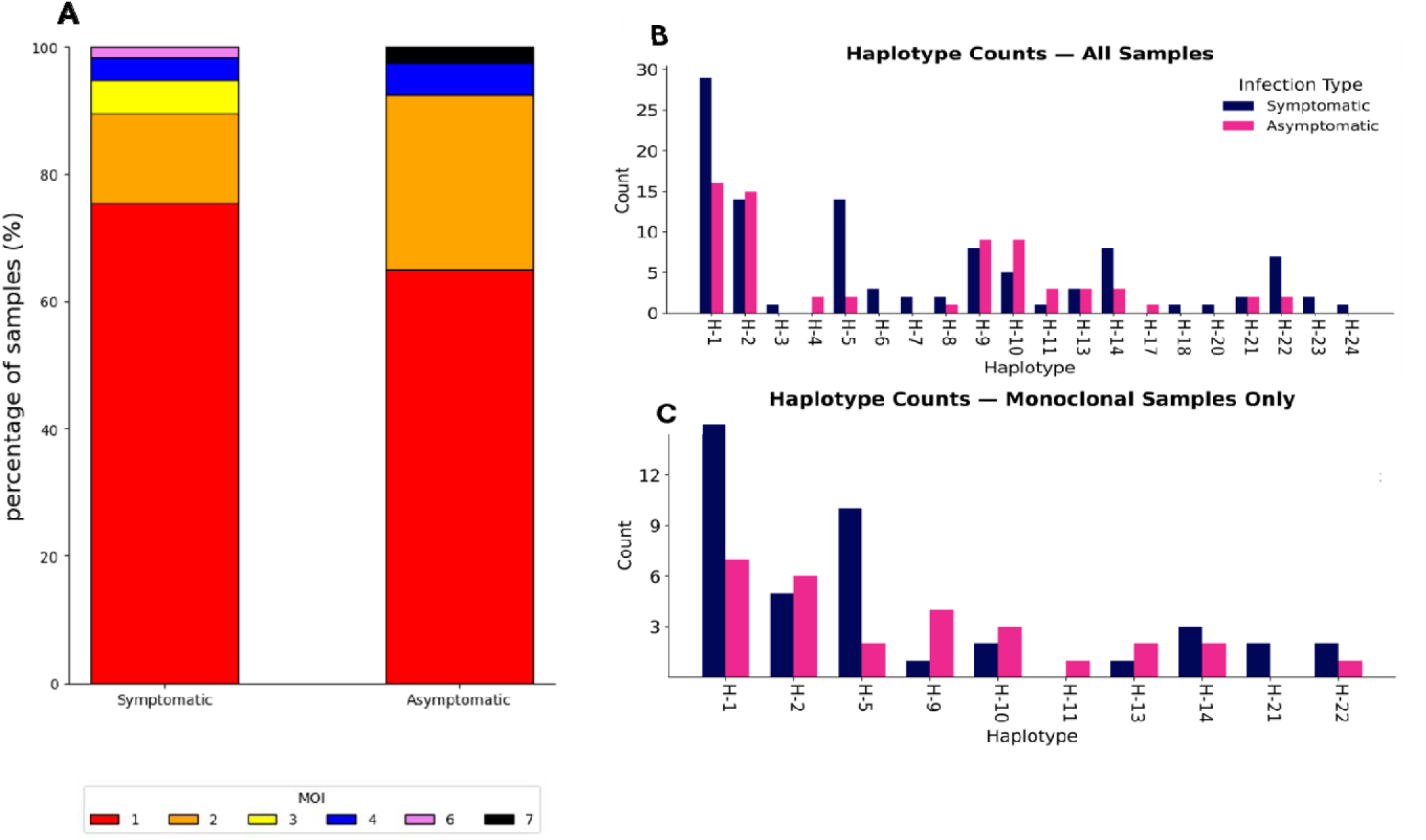
*P. vivax* clonal variation and MOI based on *pvmsp1* haplotypes identified by amplicon deep sequencing. **A**) The frequency of *P. vivax* haplotypes MOI are shown in the stacked bar chart for symptomatic and asymptomatic infections. **B**) The frequency of each haplotype among all samples including polyclonal and monoclonal infections. **C**) The frequency of each haplotype among monoclonal infections.

Consistent with the sharing of common haplotypes, the *pvmsp1* minimum spanning haplotype network revealed that the isolates in symptomatic and asymptomatic infections were largely interspersed, without clear separation between infection groups. Some haplotypes were merged into shared nodes given the sequences were identical after removing alignment gaps, reflecting high genetic similarities among parasite lineages. These included one node that comprised of H-1 and H-7, one with H-5 and H-24, another with H-10 and H-20, and a fourth with H-18, H-22, and H-23. All other nodes only contained a single haplotype (Figure 5; all sequences were presented in Supplementary file 2). Sequence analysis identified 10 segregating sites, including 6 parsimony-informative sites, with an overall nucleotide diversity (π) of 0.0087. Tajima’s D was positive but non-significant (*D*=0.65, *p*=0.25), providing no evidence of departure from neutral expectations in our samples (Figure 5).

**Figure 5.**
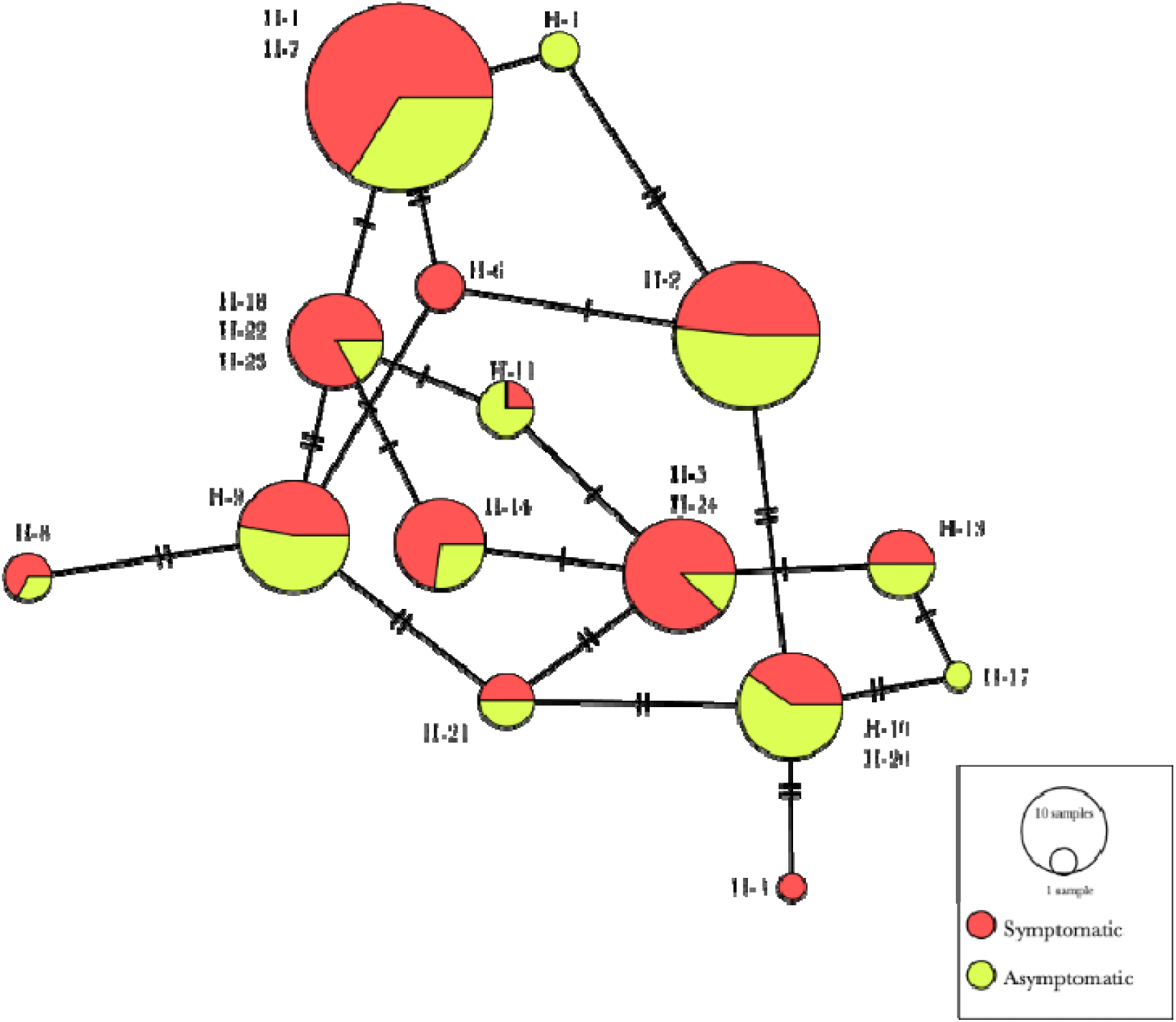
The minimum spanning haplotype network illustrating the genetic relationships among *pvmsp1* haplotypes. Each circle represents a unique haplotype identity, with circle size proportional to the number of isolates containing that haplotype. Color indicates the clinical origin of isolates, symptomatic and asymptomatic. Connecting lines represent mutational steps between haplotypes and cross-ticks on the line indicates the number of SNPs difference between the neighboring haplotype.

### Exploratory comparison of developmental marker profiles between predominant *pvmsp1* haplotypes

Given the observed overlap in parasite genetic diversity between symptomatic and asymptomatic infections, we further explored whether predominant *Pvmsp1* haplotypes were associated with distinct developmental marker expression profiles. This analysis was restricted to monoclonal infections carrying the three predominant haplotypes (H-1, H-2, and H-5) to minimize potential confounding arising from mixed-clone infections. The relative expression of the gametocyte markers *Pvs25* and *Pvs16* did not differ significantly among infections carrying H-1, H-2, and H-5 (*p* = 0.37 and *p* = 0.23, respectively; Supplementary Figure 3A and B). Similarly, *pvgdv1* expression showed no significant variation across the three haplotypes (p=0.166; supplementary Figure 3C). In contrast, the relative expression of *pvap2-g* differed significantly among haplotype groups (Kruskal–Wallis statistic = 6.74, *p* < 0.05; Supplementary Figure 3D). These findings suggest a potential association between *pvmsp1* haplotype variation and *pvap2-g* expression, although no corresponding differences were observed in the other developmental markers examined. However, these findings should be interpreted cautiously given the relatively small sample size within each haplotype group and the reliance on a single *pvmsp1* amplicon to characterize parasite genetic diversity, which may limit the resolution of parasite population structure and the robustness of these exploratory comparisons.

## Discussion

This study integrates targeted transcriptional profiling with parasite genotyping to examine *P. vivax* sexual commitment and gametocyte development in symptomatic and asymptomatic infections in Ethiopia. By quantifying molecular markers that represent sexual commitment and gametocyte maturation, the results shed light into the processes that precede parasite transmission from human to mosquito vectors. The markedly higher gametocyte prevalence and density in symptomatic infections are consistent with prior studies showing that acute infections often harbor higher parasite biomass and gametocyte carriage across endemic settings, including Ethiopia (22, 23, 25, 51). However, we found that the relative expression of *pvs25*, a marker of mature gametocyte, did not differ between symptomatic and asymptomatic infections. This finding agrees with Koepfli et al., (2021) who reported broadly similar proportions of *P. vivax* gametocytes among blood-stage parasites across settings with varying infection intensities (52). Thus, differences in total gametocyte burden may partly reflect differences in parasite biomass, while mature-gametocyte marker expression relative to that biomass remains comparable. The higher relative *pvs16* expression in symptomatic infections nevertheless indicates that the two infection groups were not identical across all developmental markers. It is noteworthy that these measurements represent transcript abundance *in vivo* at the time of sampling. It is yet to be validated *in vitro* if these represent different gametocyte conversion or maturation rates. Within each infection group, relative *pvs25* expression did not differ significantly between *P. vivax* mono-infections and mixed *P. vivax/P. falciparum* infections. This finding is consistent with the reports of limited effects of mixed infections on *P. vivax* gametocyte production (53), including a recent study in Ethiopia reporting similar *P. vivax* gametocyte prevalence and density in mono- and mixed infections (54). The results of this study lend support to the independence of *P. vivax* gametocyte production from *P. falciparum* co-infections.

Similar to *pvs25*, the relative expression of commitment markers had no significant difference between symptomatic and asymptomatic infections.. Experimental studies in *P. falciparum* have demonstrated that disruption of *pfap2-g* (55) and *pfgdv1* (56) abolishes gametocyte formation, confirming indispensable role of *gdv1* and *ap2-g* in initiating sexual development. *P. vivax* sexual commitment and gametocyte maturation are governed by distinct regulatory processes and represent temporally separated events during parasite development (13, 57). The positive correlation between *pvgdv1* and *pvap2-g* is consistent with their coordinated function within the same regulatory pathway (14, 56), while the positive correlation between *pvs16* and *pvs25* agrees with their sequential expression during gametocyte development. There is no correlations in the relative expression of the sexual commitment regulators, *pvgdv1* and *pvap2-g* with *pvs16* and *pvs25*. One plausible explanation is that these markers capture different developmental windows of the same biological process and would not be expected to peak simultaneously. Parasites expressing high levels of commitment regulators may contain a greater proportion of recently committed ring-stage parasites, whereas those with elevated *pvs16* and *pvs25* may contain parasites at later stages of gametocyte development (58). Recent single-cell transcriptomic studies demonstrate a discrete sexual *P. falciparum* transcriptional profile distinct from the asexual developmental trajectory, showing commitment-associated transcriptional signatures that preceded the activation of stage-specific gametocyte expression (13, 57). These patterns support developmental heterogeneity among infections, although they do not directly demonstrate the temporal progression of individual parasites.

The relationship between MOI and clinical presentations is often inconsistent across endemic settings (31, 47). Amplicon deep sequencing provides great resolution for detecting minority parasite clones and therefore offers an accurate estimate of within-host parasite diversity and multiplicity (32, 33, 47). In this study, 20 distinct *pvmsp1* haplotypes were detected among 97 infections, with up to seven haplotypes detected in a single asymptomatic infection. Most infections were monoclonals. The sharing of predominant haplotypes and the absence of clear separation in the haplotype network further suggest that symptomatic and asymptomatic infections arise from an overlapping parasite population. Alternatively, *Pvmsp*1 alone may not be informative to resolve recently diverged or genetically related clones. These findings are consistent with the evidence of genetic relatedness among Ethiopian *P. vivax* populations (59) and previous comparisons of infection complexity across clinical groups (31). Fewer less common haplotypes were detected in only one group, but their low frequencies make it difficult to distinguish clinical associations from sampling variation.

Despite the overlap in haplotype distribution between symptomatic and asymptomatic infections, the absence of significant differences in gametocyte marker expression among monoclonal infections carrying H-1, H-2, and H-5 suggests that the predominant *pvmsp1* haplotypes examined were not strongly associated with differences in gametocyte development. Although *pvap2-g* expression varied among the haplotype groups, this finding alone does not provide sufficient evidence for haplotype-associated differences in sexual commitment, particularly given the small sample size and the absence of corresponding differences in *pvgdv1* expression. Furthermore, variation in parasite developmental stage composition at the time of sampling may have contributed to the observed expression patterns. Nevertheless, the possibility that broader parasite genetic backgrounds influence sexual development cannot be excluded, as genetically distinct *P. vivax* lineages may differ in gametocyte carriage and transmission potential (28, 60). Therefore, larger studies incorporating broader genomic characterization, longitudinal assessment of developmental marker expression, and direct mosquito infectivity assays are needed to determine whether parasite genetic backgrounds contribute to lineage-associated differences in gametocyte development and transmission potential.

Several limitations should be considered when interpreting these findings. The relatively small number of infections, particularly for certain haplotypes of interest, limits the statistical power of commitment and gametocyte gene expressions comparison. Due to the lack of long-term culture of *P. vivax* in vitro and accessible genetic manipulation, it is yet to be validated if these gametocyte markers, *pvap2-g*, *pvgdv1*, *pvs16*, *pvs25*, precisely perform roles throughout sexual commitment and maturation at the expected steps of the gametocytogenesis process the same as in *P. falciparum*. The cross-sectional design prevented direct assessment of commitment and change in maturation rates over time. While *pvs*16/*pvs*25 transcript measurements provide indirect indicators of developmental state, they do not establish mosquito infectivity, and thus, should be interpreted with caution. In addition, a single *pvmsp*1 amplicon may underestimate MOI and limit discrimination among parasite lineages, compared to multiple gene loci.

In conclusion, symptomatic *P. vivax* infections had higher gametocyte burden, while comparable *pvs25* relative expression with asymptomatic infections. The absence of correlations between commitment and gametocyte markers, together with similarities in haplotype-associated expression, suggests variation in developmental stage composition and less contribution of parasite genetic background to heterogeneity in gametocytogenesis among natural infections. Integrating these molecular measures with longitudinal sampling, higher-resolution genotyping, and mosquito infectivity assays may help identify the infections that contribute disproportionately to *P. vivax* transmission reservoir.

## Supporting information

https://doi.org/10.5281/zenodo.24519232

## List of Abbreviations

cDAN: Complementary DNA
DNA: Deoxyribonucleic acid
DBS: Dry blood spot
GDV1: Gametocyte development 1
HP1: Heterochromatin protein 1
MOI: Multiplicity of infection
MSP1: Merozoite surface protein 1
PCR: Polymerase chain reaction
qPCR: Quantitative PCR
RT-qPCR: Reverse transcription qPCR
RNA: Ribonucleic acid
SNP: Single nucleotide polymorphism

## Declarations

### Ethics approval and consent to participants

Written consent, assent, and permission were obtained from the study participants and guardians of the children under 18 years old. The study passed through all legal processes and was approved by the Ethiopian Public Health Institute (EPHI) institutional review board (IRB, Ref no: IRB/531/2023) in Addis Ababa, Ethiopia.

## Availability of data and materials

The supporting data associated with this study are provided online in zenodo repository with the link: https://doi.org/10.5281/zenodo.24519232

## Consent for publication

Not applicable.

## Acknowledgement

We are deeply grateful to the Southern Ethiopia Regional Health Bureau, Arba Mink Public Health laboratory, Gamo Zone Health Department, and participating health facilities for their invaluable collaboration and logistical support throughout the study. Our heartfelt thanks go to all sample collectors and field staff whose dedication and efforts made the successful implementation of this research possible. Above all, we express our deepest gratitude to the study participants for their willingness, trust, and cooperation during sample collection. Finally, we sincerely thank Dr. Bernis Neneyoh Yengo for generously sharing her expertise and providing valuable guidance in relative gene expression analysis techniques.

## Authors’ contributions

A.A, J.P, E.L: conceived and designed the study; M.T, G.T, G.T, A.A: collected the samples; T.T.S, B.A, C.C.D, I.N, L.B.F.D, N.K: processed the samples; T.T.S, R.E.S: analyzed the data; T.T.S, R.E.S, B.A, G.T, H.K, A.A, J.P, E.L: wrote and edited the paper. All authors have read and approved the final manuscript.

## References

1. Organization WH. World malaria report 2025: Addressing the threat of antimalarial drug resistance Geneva: WHO; 2025 [Available from: https://www.who.int/teams/global-malaria-programme/reports/world-malaria-report-2025.

2. Organization WH. Disease outbreak news: Malaria-Ethiopia WHO; 2024 [Available from: https://www.who.int/emergencies/disease-outbreak-news/item/2024-DON542.

3. Adams JH, Mueller I. The biology of Plasmodium vivax. Cold Spring Harbor perspectives in medicine. 2017;7(9):a025585.

4. Angrisano F, Robinson LJ. Plasmodium vivax–How hidden reservoirs hinder global malaria elimination. Parasitology International. 2022;87:102526.

5. Anstey NM, Tham W-H, Shanks GD, Poespoprodjo JR, Russell BM, Kho S. The biology and pathogenesis of vivax malaria. Trends in parasitology. 2024;40(7):573–90.

6. Liu Z, Miao J, Cui L. Gametocytogenesis in malaria parasite: commitment, development and regulation. Future microbiology. 2011;6(11):1351–69.

7. Henry NB, Sermé SS, Siciliano G, Sombié S, Diarra A, Sagnon Nf, et al. Biology of Plasmodium falciparum gametocyte sex ratio and implications in malaria parasite transmission. Malaria journal. 2019;18:1–8.

8. Alemayehu A. Biology and epidemiology of Plasmodium falciparum and Plasmodium vivax gametocyte carriage: implication for malaria control and elimination. Parasite Epidemiology and Control. 2023;21:e00295.

9. Kepple D, Ford A, Little E, Kolesar G, Abagero BR, Blackwell AN, et al. From Genes to Biomarkers: Understanding the biology of malaria gametocytes and their detection. Genetic Polymorphisms: New Insights. 2022:15.

10. Chawla J, Goldowitz I, Oberstaller J, Zhang M, Pires CV, Navarro F, et al. Phenotypic screens identify genetic factors associated with gametocyte development in the human Malaria Parasite Plasmodium falciparum. Microbiology Spectrum. 2023;11(3):e04164–22.

11. Tadesse FG, Meerstein-Kessel L, Gonçalves BP, Drakeley C, Ranford-Cartwright L, Bousema T. Gametocyte sex ratio: the key to understanding Plasmodium falciparum transmission? Trends in parasitology. 2019;35(3):226–38.

12. Jeninga MD, Tang J, Selvarajah SA, Maier AG, Duffy MF, Petter M. Plasmodium falciparum gametocytes display global chromatin remodelling during sexual differentiation. BMC biology. 2023;21(1):65.

13. Dogga SK, Rop JC, Cudini J, Farr E, Dara A, Ouologuem D, et al. A single cell atlas of sexual development in Plasmodium falciparum. Science. 2024;384(6695):eadj4088.

14. Josling GA, Russell TJ, Venezia J, Orchard L, van Biljon R, Painter HJ, et al. Dissecting the role of PfAP2-G in malaria gametocytogenesis. Nature communications. 2020;11(1):1503.

15. Filarsky M, Fraschka SA, Niederwieser I, Brancucci NM, Carrington E, Carrió E, et al. GDV1 induces sexual commitment of malaria parasites by antagonizing HP1-dependent gene silencing. Science. 2018;359(6381):1259–63.

16. Russell AJ, Sanderson T, Bushell E, Talman AM, Anar B, Girling G, et al. Regulators of male and female sexual development are critical for the transmission of a malaria parasite. Cell host & microbe. 2023;31(2):305–19. e10.

17. Auwal TA, Muhammad I, Danjuma AAAJH. MOLECULAR BASIS OF GAMETOGENESIS AND SEX DETERMINATION IN Plasmodium falciparum.

18. Koepfli C, Yan G. Plasmodium gametocytes in field studies: do we measure commitment to transmission or detectability? Trends in parasitology. 2018;34(5):378–87.

19. Brancucci NM, Bertschi NL, Zhu L, Niederwieser I, Chin WH, Wampfler R, et al. Heterochromatin protein 1 secures survival and transmission of malaria parasites. Cell host & microbe. 2014;16(2):165–76.

20. Tadesse FG, van den Hoogen L, Lanke K, Schildkraut J, Tetteh K, Aseffa A, et al. The shape of the iceberg: quantification of submicroscopic Plasmodium falciparum and Plasmodium vivax parasitaemia and gametocytaemia in five low endemic settings in Ethiopia. Malaria journal. 2017;16(1):99.

21. Sumari D, Mwingira F, Selemani M, Mugasa J, Mugittu K, Gwakisa P. Malaria prevalence in asymptomatic and symptomatic children in Kiwangwa, Bagamoyo district, Tanzania. Malaria journal. 2017;16(1):222.

22. Moreno M, Torres K, Tong C, Castillo SSG, Carrasco-Escobar G, Guedez G, et al. Insights into Plasmodium vivax Asymptomatic Malaria Infections and Direct Skin-Feeding Assays to Assess Onward Malaria Transmission in the Amazon. The American journal of tropical medicine and hygiene. 2022;107(1):154.

23. Kiattibutr K, Roobsoong W, Sriwichai P, Saeseu T, Rachaphaew N, Suansomjit C, et al. Infectivity of symptomatic and asymptomatic Plasmodium vivax infections to a Southeast Asian vector, Anopheles dirus. International journal for parasitology. 2017;47(2-3):163–70.

24. Bantuchai S, Imad H, Nguitragool W. Plasmodium vivax gametocytes and transmission. Parasitology International. 2022;87:102497.

25. Hailemeskel E, Tebeje SK, Ramjith J, Ashine T, Lanke K, Behaksra SW, et al. Dynamics of asymptomatic Plasmodium falciparum and Plasmodium vivax infections and their infectiousness to mosquitoes in a low transmission setting of Ethiopia: a longitudinal observational study. Int J Infect Dis. 2024;143:107010.

26. Vallejo AF, García J, Amado-Garavito AB, Arévalo-Herrera M, Herrera S. Plasmodium vivax gametocyte infectivity in sub-microscopic infections. Malaria Journal. 2016;15(1):48.

27. Barry AE, Waltmann A, Koepfli C, Barnadas C, Mueller I. Uncovering the transmission dynamics of Plasmodium vivax using population genetics. Pathogens and global health. 2015;109(3):142–52.

28. Sondo P, Bihoun B, Tahita MC, Derra K, Rouamba T, Nakanabo Diallo S, et al. Plasmodium falciparum gametocyte carriage in symptomatic patients shows significant association with genetically diverse infections, anaemia, and asexual stage density. Malaria journal. 2021;20(1):31.

29. Barry A, Bradley J, Stone W, Guelbeogo MW, Lanke K, Ouedraogo A, et al. Higher gametocyte production and mosquito infectivity in chronic compared to incident Plasmodium falciparum infections. Nature communications. 2021;12(1):2443.

30. Pires CV, Chawla J, Sollelis L, Oberstaller J, Zhang M, Wang C, et al. Genetic factors regulating Plasmodium falciparum gametocytogenesis identified by phenotypic screens. Scientific Reports. 2024;14(1):31010.

31. Zhong D, Lo E, Wang X, Yewhalaw D, Zhou G, Atieli HE, et al. Multiplicity and molecular epidemiology of Plasmodium vivax and Plasmodium falciparum infections in East Africa. Malaria journal. 2018;17(1):185.

32. Lin JT, Hathaway NJ, Saunders DL, Lon C, Balasubramanian S, Kharabora O, et al. Using amplicon deep sequencing to detect genetic signatures of Plasmodium vivax relapse. The Journal of infectious diseases. 2015;212(6):999–1008.

33. He X, Zhong D, Zou C, Pi L, Zhao L, Qin Y, et al. Unraveling the complexity of imported malaria infections by amplicon deep sequencing. Frontiers in Cellular and Infection Microbiology. 2021;11:725859.

34. Lerch A, Koepfli C, Hofmann NE, Messerli C, Wilcox S, Kattenberg JH, et al. Development of amplicon deep sequencing markers and data analysis pipeline for genotyping multi-clonal malaria infections. BMC genomics. 2017;18(1):864.

35. Yutura G, Massebo F, Eligo N, Kochora A, Wegayehu T. Prevalence of malaria and associated risk factors among household members in South Ethiopia: a multi-site cross-sectional study. Malaria journal. 2024;23(1):143.

36. Bereczky S, Mårtensson A, Gil JP, Färnert A. Short report: Rapid DNA extraction from archive blood spots on filter paper for genotyping of Plasmodium falciparum. Am J Trop Med Hyg. 2005;72(3):249–51.

37. Little E, Shenkutie TT, Negash MT, Abagero BR, Abebe A, Popovici J, et al. Prevalence and characteristics of Plasmodium vivax gametocytes in Duffy-positive and Duffy-negative populations across Ethiopia. The American journal of tropical medicine and hygiene. 2024;110(6):1091–9.

38. Lo E, Yewhalaw D, Zhong D, Zemene E, Degefa T, Tushune K, et al. Molecular epidemiology of Plasmodium vivax and Plasmodium falciparum malaria among Duffy-positive and Duffy-negative populations in Ethiopia. Malaria journal. 2015;14(1):84.

39. Canier L, Khim N, Kim S, Sluydts V, Heng S, Dourng D, et al. An innovative tool for moving malaria PCR detection of parasite reservoir into the field. Malaria journal. 2013;12(1):405.

40. Lima NF, Bastos MS, Ferreira MU. Plasmodium vivax: reverse transcriptase real-time PCR for gametocyte detection and quantitation in clinical samples. Experimental parasitology. 2012;132(3):348–54.

41. De Souza AM, De Araújo FC, Fontes CJ, Carvalho LH, De Brito CF, De Sousa TN. Multiple-clone infections of Plasmodium vivax: definition of a panel of markers for molecular epidemiology. Malaria Journal. 2015;14(1):330.

42. Gadalla AA, Siciliano G, Farid R, Alano P, Ranford-Cartwright L, McCarthy JS, et al. Real-time PCR assays for detection and quantification of early P. falciparum gametocyte stages. Scientific Reports. 2021;11(1):19118.

43. Kosasih A, Koepfli C, Dahlan MS, Hawley WA, Baird JK, Mueller I, et al. Gametocyte carriage of Plasmodium falciparum (pfs25) and Plasmodium vivax (pvs25) during mass screening and treatment in West Timor, Indonesia: a longitudinal prospective study. Malar J. 2021;20(1):177.

44. Livak KJ, Schmittgen TD. Analysis of relative gene expression data using real-time quantitative PCR and the 2(-Delta Delta C(T)) Method. Methods. 2001;25(4):402–8.

45. Glenn TC, Nilsen RA, Kieran TJ, Sanders JG, Bayona-Vásquez NJ, Finger JW, et al. Adapterama I: universal stubs and primers for 384 unique dual-indexed or 147,456 combinatorially-indexed Illumina libraries (iTru & iNext). PeerJ. 2019;7:e7755.

46. Ford CT. Docker Image for HaplotypR GitHub2020 [Available from: https://hub.docker.com/r/cford38/haplotypr.

47. Zhong D, Koepfli C, Cui L, Yan G. Molecular approaches to determine the multiplicity of Plasmodium infections. Malar J. 2018;17(1):172.

48. Larsson A. AliView: a fast and lightweight alignment viewer and editor for large datasets. Bioinformatics. 2014;30(22):3276–8.

49. Leigh J, Bryant D. PopART: Full-Feature Software for Haplotype Network Construction. Methods in Ecology and Evolution. 2015;6.

50. Bandelt HJ, Forster P, Rohl A. Median-joining networks for inferring intraspecific phylogenies. Mol Biol Evol. 1999;16(1):37–48.

51. Tadesse FG, Slater HC, Chali W, Teelen K, Lanke K, Belachew M, et al. The relative contribution of symptomatic and asymptomatic Plasmodium vivax and Plasmodium falciparum infections to the infectious reservoir in a low-endemic setting in Ethiopia. Clinical infectious diseases. 2018;66(12):1883–91.

52. Koepfli C, Nguitragool W, de Almeida ACG, Kuehn A, Waltmann A, Kattenberg E, et al. Identification of the asymptomatic Plasmodium falciparum and Plasmodium vivax gametocyte reservoir under different transmission intensities. PLoS neglected tropical diseases. 2021;15(8):e0009672.

53. Holzschuh A, Gruenberg M, Hofmann NE, Wampfler R, Kiniboro B, Robinson LJ, et al. Co-infection of the four major Plasmodium species: Effects on densities and gametocyte carriage. PLoS neglected tropical diseases. 2022;16(9):e0010760.

54. Chali W, Ejigu LA, Atele T, Sisay S, Jebessa G, Habtamu G, et al. Plasmodium vivax and Plasmodium falciparum mixed infections in human and mosquito hosts: The impact of multi-species infection on parasite densities and transmission to mosquitoes. PLOS Neglected Tropical Diseases. 2026;20(7):e0014148.

55. Xu Y, Qiao D, Wen Y, Bi Y, Chen Y, Huang Z, et al. PfAP2-G2 is associated to production and maturation of gametocytes in Plasmodium falciparum via regulating the expression of PfMDV-1. Frontiers in microbiology. 2021;11:631444.

56. Eksi S, Morahan BJ, Haile Y, Furuya T, Jiang H, Ali O, et al. Plasmodium falciparum gametocyte development 1 (Pfgdv1) and gametocytogenesis early gene identification and commitment to sexual development. 2012.

57. Sà JM, Cannon MV, Caleon RL, Wellems TE, Serre D. Single-cell transcription analysis of Plasmodium vivax blood-stage parasites identifies stage- and species-specific profiles of expression. PLoS Biol. 2020;18(5):e3000711.

58. Guttery DS, Roques M, Holder AA, Tewari R. Commit and transmit: molecular players in Plasmodium sexual development and zygote differentiation. Trends in parasitology. 2015;31(12):676–85.

59. Kebede AM, Sutanto E, Trimarsanto H, Benavente ED, Barnes M, Pearson RD, et al. Genomic analysis of Plasmodium vivax describes patterns of connectivity and putative drivers of adaptation in Ethiopia. Scientific Reports. 2023;13(1):20788.

60. Vareta J, Horstman NA, Adams M, Seydel KB, McCann RS, Cohee LM, et al. Genotyping Plasmodium falciparum gametocytes using amplicon deep sequencing. Malaria Journal. 2024;23(1):96.

