## Supplementary material for "Gametocyte development and *msp1* diversity in symptomatic and asymptomatic *Plasmodium vivax* infections in Ethiopia": https://doi.org/10.5281/zenodo.24519232: Supplementary table and figures.docx

| Variables | | Clinical conditions, n (%) | | | |
| --- | --- | --- | --- | --- | --- |
|  |  | Symptomatic | Asymptomatic | OR (95% CI) | *p*-value |
| Infection types | P. vivax only | 101 (45.7) | 120 (54.3) | * |  |
|  | Mixed (Pf + Pv) | 14 (60.9) | 9 (30.1) | 0.54 (0.22-1.3) | 0.17 |
| Sex | Male | 69 (51.1) | 66 (48.9) | * |  |
|  | Female | 46 (42.2) | 63 (57.8) | 1.43 (0.86-2.4) | 0.17 |
| Age group | 4-15 years | 9 | 64 | 6.5 (2.6-16.21) | <0.001 |
|  | 16-30 years | 85 | 42 | 0.45 (0.22-0.91) | 0.024 |
|  | 31-66 years | 21 | 23 | * |  |
| Residence | Urban | 107 (94.7) | 6 (5.3) | * |  |
|  | Rural | 8 (9.2) | 79 (90.8) | 176 (58.7-527.8) | <0.001 |
| Clonal diversity | Polyclonal | 20 (57.14) | 15 (42.86) | * |  |
|  | Monoclonal | 44 (62.86) | 26 (37.14) | 0.8 (0.34-1.8) | 0.57 |

**Supplementary table 1**. Distribution of *P. vivax* infections among various socio-demographic factors in symptomatic and asymptomatic clinical conditions.

**Supplementary table 2**. List of primers used for PCR amplification

| **Name of primers** | **Primer sequences** | **Amplicon size** |
| --- | --- | --- |
| ***Plasmodium vivax* gene expression** | | |
| Pvs25_F | 5’-AACGAAGGGCTGGTGCACCTTT-3’ | 267 bp |
| Pvs25_R | 5’-AGCAACCTGCACTTTGGATTTCCG-3’ |  |
| Pvs16_F | 5’-ATTCCACTTCGCACGTTCC-3’ | 222 bp |
| Pvs16_R | 5’-AAGAGGAGGATTAGGGAGAAGG-3’ |  |
| PvGDV1_F | 5-GAAATCGAACCCTCCAACTACG-3 | 146 bp |
| PvGDV1_R | 5-TCTACTGCTTCCTTCTTGTTGC-3 |  |
| PvAP2G_F | 5’- CTAACCTGTGCGTAGATAGC-3’ | 215 bp |
| PvAP2G_R | 5’- TTCTTTGTGCTCGTTCCC-3’ |  |
| Pv_aldolase_F | 5’-GACAGTGCCACCATCCTTACC-3’ | 191 bp |
| Pv_aldolase_R | 5’-CCTTCTCAACATTCTCCTTCTTTCC-3’ |  |
| Pv_βtubulin_F | 5’-CATGTTCGTTAAGATTTCCTGGT-3’ | 112 bp |
| Pv_βtubulin_R | 5’-GTTAGTGGTGCAAAACCAATCA-3’ |  |
| ***Plasmodium* screening primers** | | |
| Pv_18SrRNA_F | 5’-GCTTTGTAATTGGAATGATGGGAAT-3’ | 216 bp |
| Pv_18SrRNA_R | 5’-ATGCGCACAAAGTCGATACGAAG-3’ |  |
| Pf_18SrRNA_F | 5’-GTAATTGGAATGATAGGAATTTACAAGGT-3’ | 133 bp |
| Pf_18SrRNA_R | 5’-TCAACTACGAACGTTTTAACTGCAAC-3’ |  |
| ***Plasmodium* cytB primers** | | |
| PlacytB_Screening_F | 5’-TGGAGTGGATGGTGTTTTAGA-3’ | 400 bp |
| PlacytB_Screening_R | 5’-ACCCTAAAGGATTTGTGCTACC-3’ |  |
| Pf_cytB_F | 5’-ATGGATATCTGGATTGATTTTATTTATGA-3’ | 154 bp |
| Pf_cytB_R | 5’-TCCTCCACATATCCAAATTACTGC-3’ |  |
| Pv/Pk_cytB_F | 5’-TGCTACAGGTGCATCTCTTGTATTC-3’ | 165 bp |
| Pv/Pk_cytB_R | 5’-ATTTGTCCCCAAGGTAAAACG-3’ |  |
| Pm_cytB_F | 5’-ACAGGTGCATCACTTGTATTTTTTC-3’ | 213 bp |
| Pm_cytB_R | 5’-TGCTGGAATTGAAGATAATAAATTAGTAATAACT-3’ |  |
| Po_cytB_F | 5’-GTTATATGGTTATGTGGAGGATATACTGTT-3’ | 82 bp |
| Po_cytB_R | 5’-CGAATGGAAGAATAAAATGTAGTACG-3’ |  |

**Supplementary table 3**. *P. vivax msp1* haplotypes identified in monoclonal and polyclonal infections in Arbaminch, Ethiopia.

| Haplotype | Number of haplotypes (%) | Monoclonal coverage (%) | Polyclonal coverage (%) |
| --- | --- | --- | --- |
| H-1 | 39(26.9) | 25/39 (64.2) | 14/39 (35.9) |
| H-2 | 25 (17.2) | 10/25 (40) | 15/25 (60) |
| H-3 | 1 (0.7) | 0 | 1/1 (100) |
| H-4 | 2 (1.4) | 0 | 2/2 (100) |
| H-5 | 15 (10.3) | 11/15 (73.3) | 4/15 (26.7) |
| H-6 | 1(0.7) | 0 | 1/1 (100) |
| H-7 | 2 (1.4) | 0 | 2/2(100) |
| H-8 | 2(1.4) | 0 | 2/2 (100) |
| H-9 | 13 (8.9) | 4/13 (30.7) | 9/13 (69.3) |
| H-10 | 12 (8.3) | 5/12 (41.7) | 7/12 (58.3) |
| H-11 | 2(1.4) | 1/2 (50) | 1/2 (50) |
| H-13 | 4(2.7) | 2/4 (50) | 2/4 (50) |
| H-14 | 9(6.2) | 5/9 (55.5) | 4/9 (44.5) |
| H-17 | 1 (0.7) | 0 | 1/1 (100) |
| H-18 | 1 (0.7) | 0 | 1/1 (100) |
| H-20 | 1 (0.7) | 0 | 1/1 (100) |
| H-21 | 4 (2.7) | 2/4 (50) | 2/4 (50) |
| H-22 | 8(5.5) | 3/8 (37.5) | 5/8 (62.5) |
| H-23 | 2 (1.4) | 0 | 2/2 (100) |
| H-24 | 1 (0.7) | 0 | 1/1 (100) |
| Total | 145 (100) | 68/145 (46.9) | 77/145 (53.1) |

H: represents haplotype

**Supplementary table 4**. Distribution of *pvmsp1* haplotypes among infection groups

| Haplotype | Symptomatic (%) | Asymptomatic (%) | Total (%) |
| --- | --- | --- | --- |
| H-1 | 23 (58.97) | 16 (41.03) | 39 (100) |
| H-2 | 11 (44) | 14 (56) | 25 (100) |
| H-3 | 1 (100) | 0 | 1 (100) |
| H-4 | 0 | 2 (100) | 2 (100) |
| H-5 | 13 (86.7) | 2 (13.3) | 15 (100) |
| H-6 | 1(100) | 0 | 1 (100) |
| H-7 | 2 (100) | 0 | 2 (100) |
| H-8 | 1 (50) | 1 (50) | 2 (100) |
| H-9 | 5 (41.7) | 7 (58.3) | 12 (100) |
| H-10 | 4 (33.3) | 8 (66.7) | 12 (100) |
| H-11 | 0 | 3 (100) | 3 (100) |
| H-13 | 2 (50) | 2 (50) | 4 (100) |
| H-14 | 6 (66.7) | 3 (33.3) | 9 (100) |
| H-17 | 1 (100) | 0 | 1 (100) |
| H-18 | 1 (100) | 0 | 1 (100) |
| H-20 | 1 (100) | 0 | 1 (100) |
| H-21 | 2 (50) | 2 (50) | 4 (100) |
| H-22 | 6 (75) | 2 (25) | 8 (100) |
| H-23 | 2 (100) | 0 | 2 (100) |
| H-24 | 1 (100) | 0 | 1 (100) |
| Total | 83 (57.2) | 62 (42.8) | 145 (100) |

   
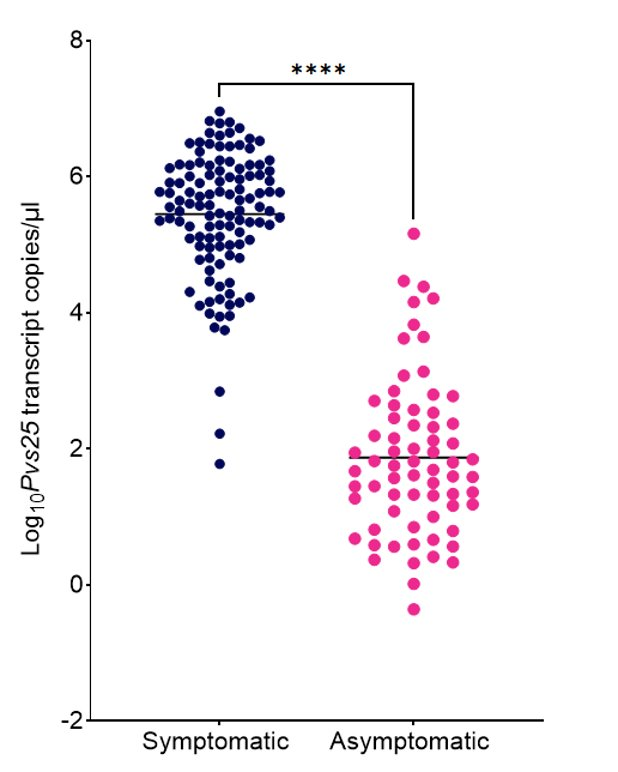

**Supplementary figure 1**. Comparison of gametocyte gene expressions between symptomatic and asymptomatic infections (p<0.001).

  
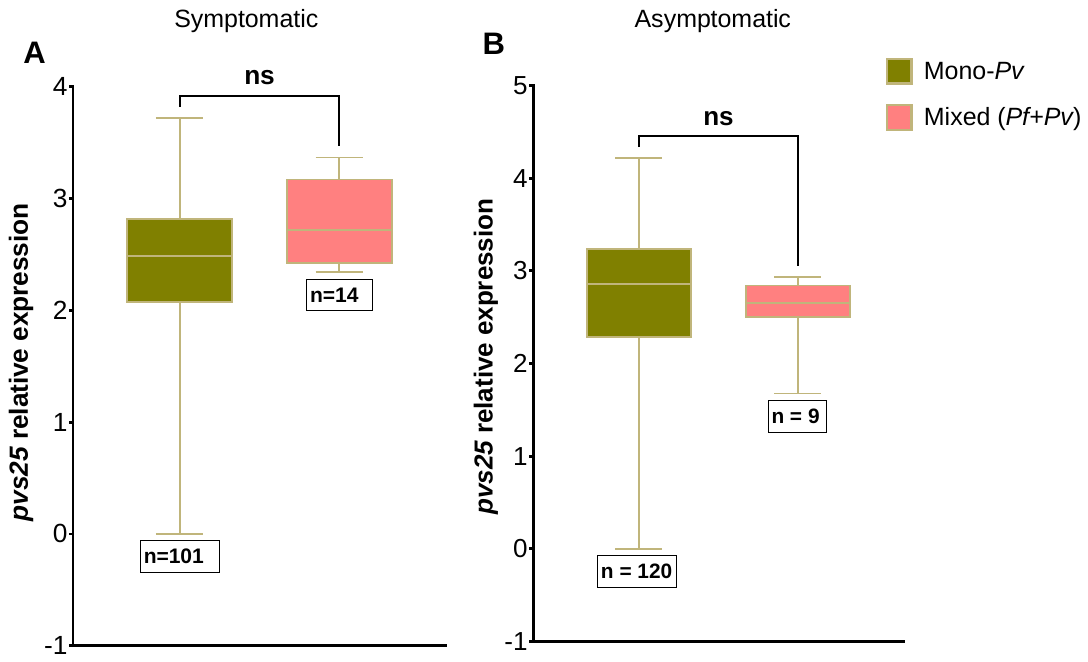
**Supplementary figure 2**. Comparison of *Pvs25* relative expression between *Pv-*mono and mixed (*Pf* + *Pv*) infections. **A)** symptomatic infections (p = 0.058). **B**) asymptomatic infections (p = 0.18).

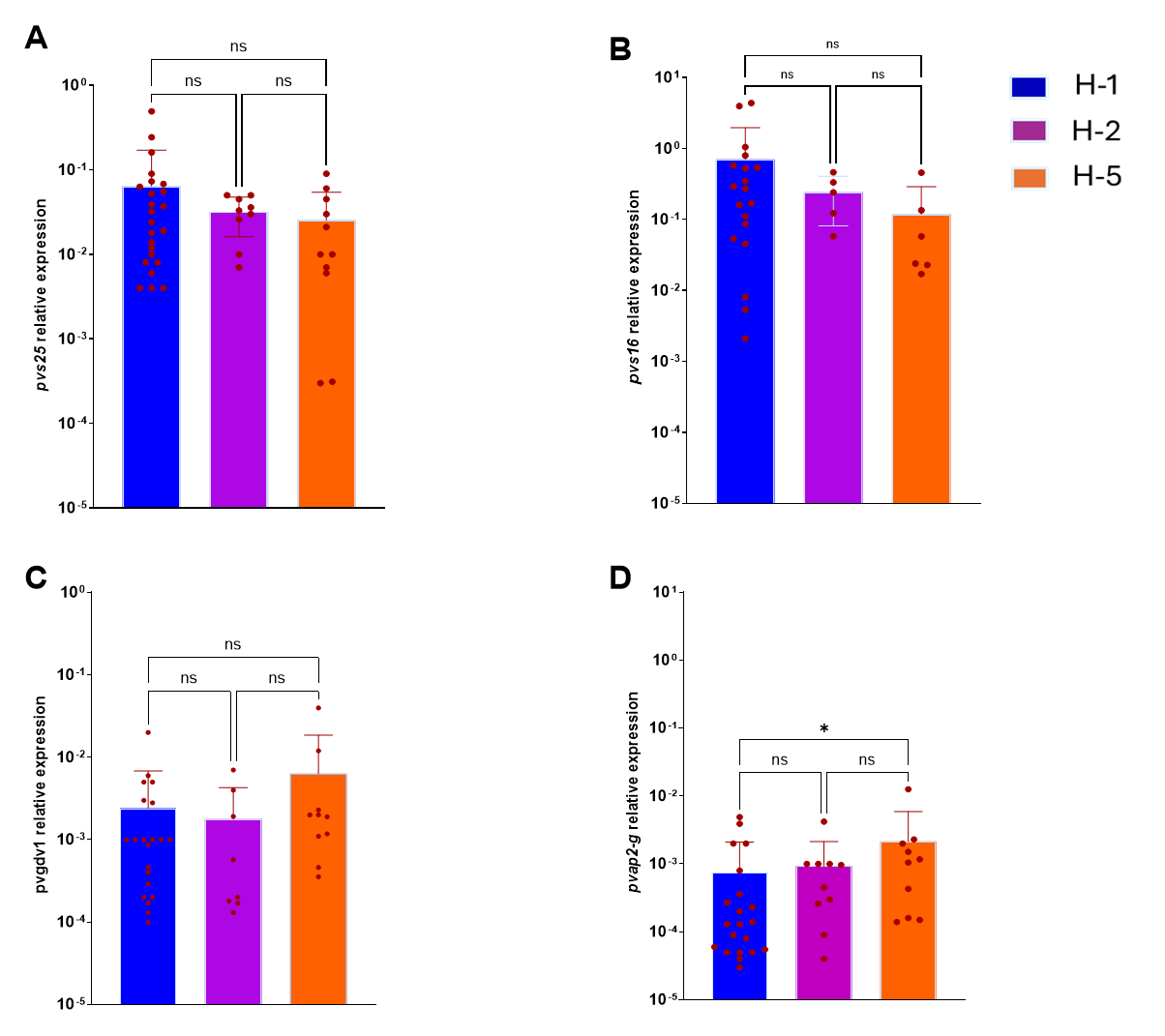

**Supplementary figure 3**. Barplot shows expression of sexual commitment and gametocyte markers among *P. vivax* haplotypes. **A & B**) Relative expression of *P. vivax* gametocyte markers (*pvs25* and *pvs16*) among the most frequent haplotypes identified in all infections showed no difference between H-1, H-2, and H-5 (pvs25: Kruskal Wallis = 1.99, *p*=0.37 and pvs16: Kruskal Wallis = 2.93, *p*=0.23). **C & D**) Relative expression of *P. vivax* sexual commitment markers, *pvgdv1* (Kruskal Wallis = 3.59, *p*=0.166) and pvap2-g (Kruskal Wallis = 6.74, *p*=0.034) among H-1, H-2, and H-5 Haplotypes.
